# A roadmap to characterising microsatellites in the territorial and charismatic agamid lizard endemic to India (Indian Peninsular Rock Agama – *Psammophilus dorsalis*, Family: Agamidae)

**DOI:** 10.64898/2026.11.25.769073

**Authors:** Gokul Valiya Parambil, Tenzin Palden, Raja Kullayiswamy, Praveen Karanth, Kavita Isvaran

## Abstract

Genotyping individuals of a species is essential for investigating genetic and evolutionary processes that shape natural populations. However, genetic resources at present are unevenly available across taxonomic groups, with gaps in genetic information in reptiles and lizards.

Here we describe methods for development and characterisation of microsatellites in *Psammophilus dorsalis*, a polygynous and territorial lizard species, endemic to peninsular India. This species lives for a year in the wild, and adults experience a single breeding season. Due to a short lifespan and diverse behavioural and chromatic traits, *P. dorsalis* has been a study system for more than 20 research articles since 2000, addressing behavioural and eco-evolutionary questions. We characterised microsatellites and used them to assess genetic variation among 325 individuals sampled over 4 years from a natural population of these lizards in Rishi Valley, Andhra Pradesh, India.

We find that only six microsatellite marker loci with very high heterozygosity are sufficient to characterise genotypic variation among *P. dorsalis* individuals. This study is one of very few studies that characterise microsatellite markers for lizard species in India, demonstrating their application in individual level genotyping to uncover genetic processes acting in a population. These microsatellite markers provide valuable genetic resources for future population genetic and evolutionary studies in *P. dorsalis* and other Indian agamids.

## 1 Introduction

*Psammophilus dorsalis* or the Peninsular or Indian rock agama is an endemic agamid (Family:Agamidae), and a generalist insectivore, widely distributed across peninsular India. This lizard species is dimorphic and dichromatic, with males being considerably larger and more conspicuous than females, and lives for one-year in the wild (Figure 1)(Radder et al. 2005; Deodhar and Isvaran 2017). We characterised and genotyped a natural population of *Psammophilus dorsalis,* in Rishi Valley, Andhra Pradesh (13.63°N, 78.45°E). This study is part of a long-term project investigating behavioural ecology and life-history evolution in this population of lizards.

**Figure 1:**
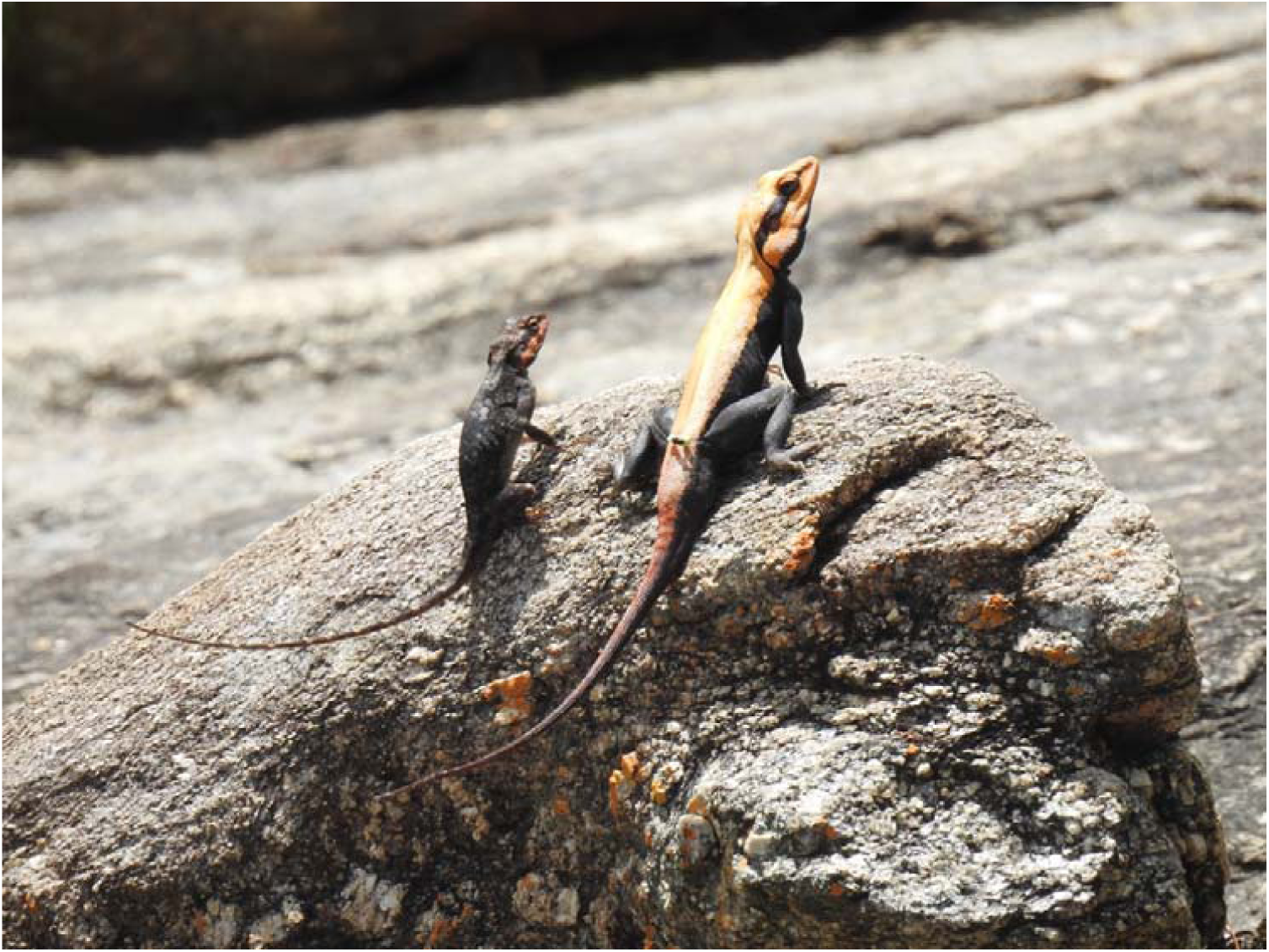
Image of wild caught and tagged *Psammophilus dorsalis* female (left) and male(right) in their breeding colours (Photo by Advait Pai). Unique bead sequences for individual identification can be observed.

*Psammophilus dorsalis* is an emerging lizard study system in India with more than 20 research articles published since 2000. Research interest in this species reflects its life-history, strikingly dynamics colourations and complex behaviours associated with mating, competition, and predator avoidance, and widespread abundance in urban and rural parts of peninsular India (Figure 1) (Amdekar and Thaker 2019; Balakrishna et al. 2016; Deodhar and Isvaran 2017; Ranade and Isvaran 2022; Radder, Saidapur, Shine, et al. 2006). Adult *P. dorsalis* lizards experience a single breeding season from May to October in their one-year lifespan, during which adults intensely compete for access to territories and mating opportunities (Deodhar and Isvaran 2017; Ranade et al. 2022). Individuals express multiple behavioural and morphological traits that are expected to influence individual fitness during their short lifespan and single breeding season (Valiya Parambil and Isvaran 2025; Amdekar and Thaker 2019; Sridharan et al. 2023; Deodhar and Isvaran 2018; Radder, Saidapur, Shine, et al. 2006). These lizards thus experience intense selection pressures that are likely to maintain a diverse suite of traits associated with competition, mating, and reproduction (Valiya Parambil and Isvaran 2025; Deodhar and Isvaran 2018).

To investigate questions about the evolution of behavioural and life history strategies and the impact of anthropogenic factors on the evolutionary ecology of this species, genotyping of individuals within and across populations is crucial. Genotyping individuals, especially with long-term ecological studies, allow us to uncover relationships between individuals across generations such as inter-individual relatedness and parentage. Using these measures, we can quantify trait heritability, selection gradients, reproductive fitness, and other parameters that are required for addressing questions on evolution of traits and population genetics.

We developed microsatellite markers for *Psammophilus dorsalis* to facilitate genotyping and identification of unique individuals in this population. Microsatellites, alternatively simple sequence repeats (SSR) or short tandem repeats (STR), are short DNA motifs typically of 1-6 base pairs in length that are repeated in tandem at multiple locations in the genome, e.g. (ATGC)_6_ or (AT)_20_(Bruford and Wayne 1993). Microsatellites are typically present in non-coding regions of the genome in abundance and are neutral, but they have high mutation rates due to replication slippages (Bruford and Wayne 1993; Flanagan and Jones 2019). These characteristics make microsatellite SSRs polymorphic and highly variable among individuals, making them useful for the genetic analysis of organisms (Flanagan and Jones 2019).

Because individuals inherit microsatellite alleles from their parents, shared alleles can be used to infer and ascertain genetic relationships between individuals including relatedness, sibship, and parent–offspring relationships (Bruford and Wayne 1993; Kim and Sappington 2013). Microsatellite loci are amplified using the polymerase chain reaction (PCR) and processed using fragment analysis to estimate length and assess allele diversity (indexing the number of repeats) (Bruford and Wayne, 1993). Genetic analysis studies typically use a combination of multiple (~ 4-12) microsatellite markers for the unique identification of individuals. This further makes microsatellite genotyping of wild populations with large sample sizes of individual comparatively inexpensive (Flanagan and Jones 2019; Kim and Sappington 2013).

We describe the protocol for optimisation of microsatellite markers for a population of *Psammophilus dorsalis* in detail. We further estimate population genetic parameters using the microsatellite markers for a set of 325 individuals (males, females, and juveniles) captured and tagged across four generations, i.e. years (2015, 2016, 2021, and 2022).

## 2 Methods

### 2.1 Sample Collection & Genomic DNA Extraction

Whole blood samples were collected from three male *Psammophilus dorsalis* individuals found near Jawaharlal Nehru Centre for Advanced Scientific Research (JNCASR), Bengaluru, India. Genomic DNA of all tissue samples in this study were extracted using Macherey Nagel NucleoSpin Tissue Kit (MN Catalogue no: 740952.50) at the Evolving-Phylo lab at the Centre for Ecological Sciences, Indian Institute of Science (IISc) and whole genome sequencing was outsourced to Clevergene Biocorp Private Limited.

### 2.2 Library preparation & Whole Genome Sequencing (WGS)

Microsatellite-enriched DNA library preparation was sequenced on a HiSeq platform. Whole-genome sequencing libraries were prepared using 300 ng of intact DNA that were fragmented to targeting fragment sizes of 275 to 475 bp. The resulting fragments underwent end repair, where the overhangs were converted to blunt ends. Blunt-ended fragments were then adenylated by adding a single A(Adenine) nucleotide to the 3′ ends. Adapters were ligated to the adenylated ends and cleaved with the USER enzyme. The fragments were purified using AMPure XP beads to obtain a final library size of 400-600bp. The fragments were subjected to a short PCR, followed by purification and elution in 0.1X TE buffer. Libraries that passed quality control (QC) were diluted to a 2nM concentration, pooled into a single sample, and processed further for whole-genome sequencing (2 × 150bp paired-end sequencing). Subsequently, NGS Data QC was performed using FastQC and MultiQC software and reads were quality trimmed using fastp. Reads that passed QC were assembled into contigs using Megahit v1.1.3; contigs shorter than 200 bp were removed from the assembly. The library preparation and WGS was outsourced to Clevergene Biocorp Private Limited.

### 2.3 SSR identification and primer design

SSRs were screened and identified using the MicroSAtellite identification tool (MISA), and primers were designed using Primer3 and an in-house Perl script. A total of 81,516 SSRs of di, tri, tetra, penta, and hexa nucleotide repeats were identified (Table 1). Seventy SSR loci met the selection criteria of having tetranucleotide, simple sequence repeat motifs, with more than five repeat units. From the 70 shortlisted SSR loci, 40 SSR loci were selected for primer design.

**Table 1.**
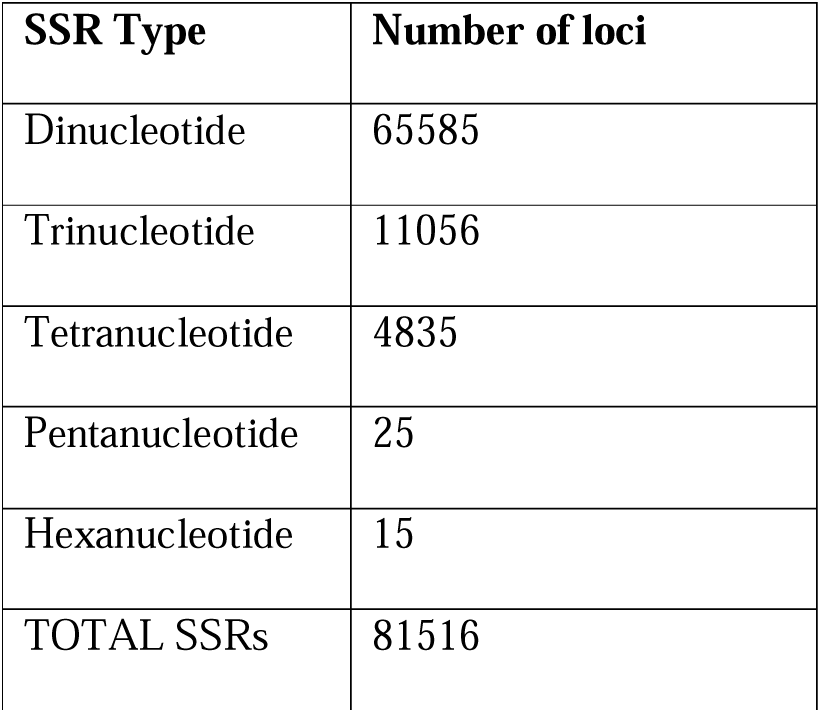
Summary of SSRs identified in sample EP7.

| **SSR Type** | **Number of loci** |
|---|---|
| Dinucleotide | 65585 |
| Trinucleotide | 11056 |
| Tetranucleotide | 4835 |
| Pentanucleotide | 25 |
| Hexanucleotide | 15 |
| TOTAL SSRs | 81516 |

### 2.4 PCR amplification and Sanger sequencing of selected SSR loci

The 40 candidate primer pairs were synthesised by Barcode Biosciences Private Limited, Bengaluru. Polymerase chain reactions (PCRs) were performed using GeneI PCR kit (catalogue no: 0602500051730, PI no: MME25J) in the BioRad S1000 Thermal Cycler. For the PCRs, the genomic extract from liver tissues was used as the template (samples named EP3.0 or EP3.7). Each PCR consisted of 10 μM of primers, 0.2 mM dNTP mix, 1x Taq buffer, 2.5 mM MgCl2, 0.35 U/μL Taq Polymerase, and a final volume of 25 μL made up with MilliQ (Millipore) water. The PCR programme consisted of initial denaturation at 95°C for 5 minutes, followed by 30 cycles of denaturation at 95°C for 35 seconds, annealing (at appropriate temperature for each primer sequence) for 35 seconds, and extension at 72°C for 60 seconds. A final extension was performed at 72°C for 5 minutes. PCR products were then subjected to 2% agarose gel electrophoresis.

Samples that yielded a positive result in PCR and showed clear, thick amplified bands in the agarose gel were then outsourced to Barcode Biosciences Private Limited, Bengaluru, for Sanger sequencing. DNA samples were successfully amplified for only a subset of the primers. DNA amplified using only 17 out of 40 primers passed QC up to the Sanger sequencing stage and showed positive Sanger sequencing (Table 2).

**Table 2:**
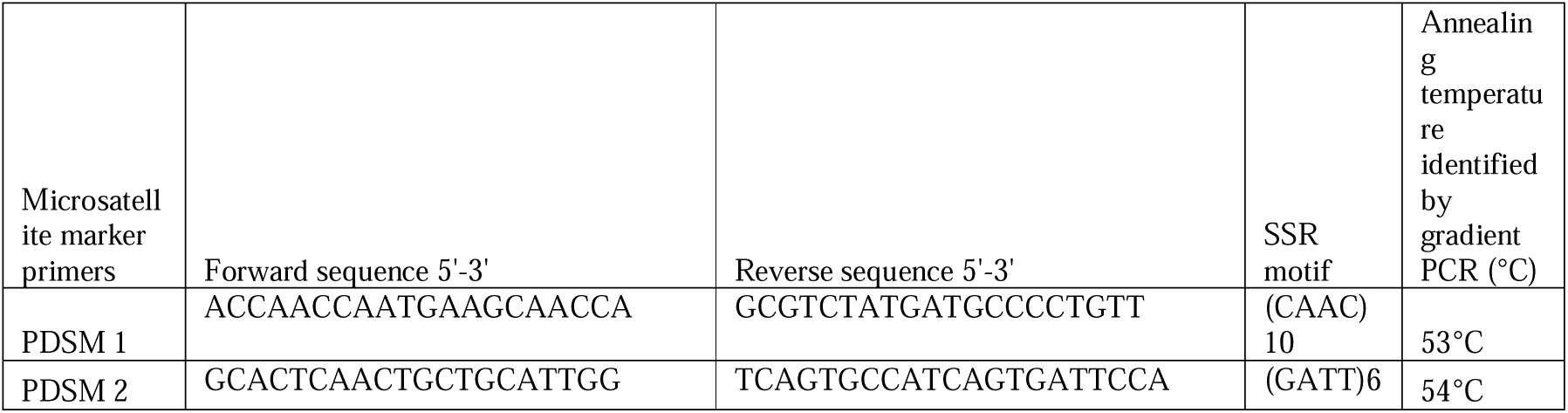
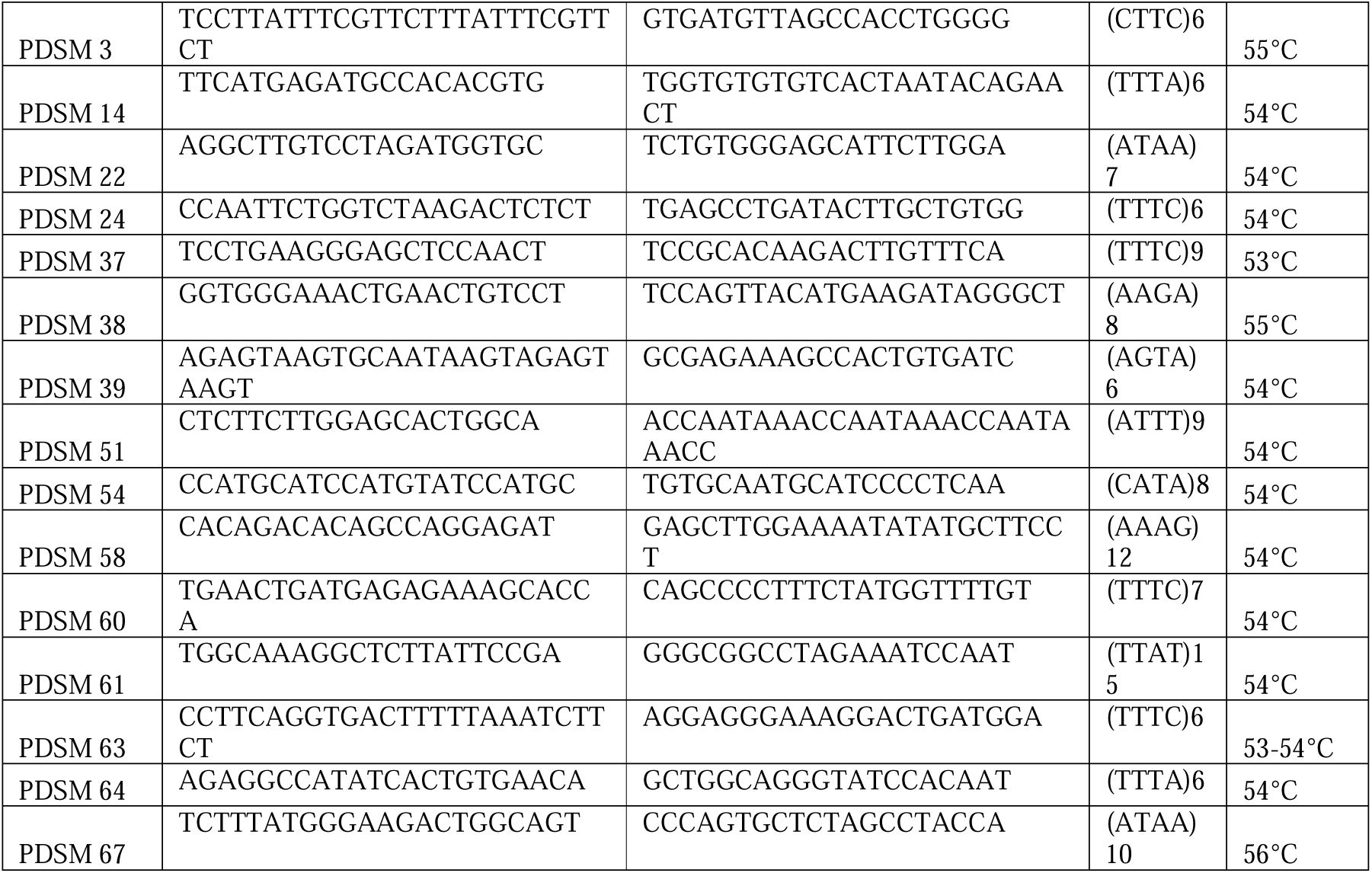
Subset of 17 primers that were used for further testing microsatellite marker performance in genotyping and individual identification.

### 2.5 Optimisation of the annealing temperatures of primers using gradient PCRs

Gradient PCRs were performed to identify the precise annealing temperatures and optimise conditions for proper amplification of fragments using the 17 candidate primers (Table 2). All PCRs from henceforward were performed using the Applied Biosystems MiniAmp Plus Thermal Cycler. The general reaction constituents were optimised to a final reaction volume of 20μL with 2.5 mM MgCl_2,_ 1x Taq buffer, 0.2 mM dNTPs, 0.2 μM forward and reverse primers, 0.2 U/μL of Taq polymerase, with Milli-Q water as the solvent. Extracted DNA concentrations used in these reactions ranged from ~10 to 100 ng/μL. The specific PCR conditions are as follows: initial denaturation at 95°C for 3 minutes, and 40 cycles of denaturation at 95°C for 1 minute, annealing at temperatures varying between 53-58°C for 30 seconds, extension at 72°C for 40 seconds, and followed by a final extension at 72°C for 5 minutes. 2% agarose gel electrophoresis was used to compare amplification and confirm products of the expected size at different annealing temperatures for each primer.

### 2.6 Synthesising the fluorescently labelled primers and identifying the annealing temperatures using gradient PCRs

After establishing the optimal annealing temperature, fluorescently labelled primers were synthesised by Barcode Biosciences Private Limited, Bengaluru with the reverse primer labelled at its 5’-end with 6FAM (6-carboxyfluorescein) whereas the forward primers were unlabelled. Gradient PCRs were performed again to ascertain the optimal annealing temperature for the reactions using fluorescently labelled primers.

### 2.7 Tagging and tissue collection for population level analysis

For population level analysis, *Psammophilus dorsalis* lizards were captured at our study site in Rishi Valley, Andhra Pradesh, India. Captured lizards were tagged using combinations of coloured ceramic beads on the base of their tail and given unique identification codes (visible in Figure 1). During the tagging procedure, tail or toe clippings were taken as the source of DNA, stored in 99% ethanol, and used for further molecular analysis. In each year, we attempted to capture, tag, and collect tissue samples as many adults as possible, with the numbers captured between 85 and 95 % of the population as estimated from regular censuses conducted at the study site (Deodhar and Isvaran 2017; Ranade and Isvaran 2022).

### 2.8 Selection of the final set of microsatellite marker set for the *P. dorsalis* population at Rishi Valley using a set of 25 individual DNA samples from the population

To evaluate marker performance and allelic diversity, the 17 fluorescently labelled primer pairs were tested using DNA samples from tail tissue (or clawed digit) of 25 *Psammophilus dorsalis* individuals sampled in 2021. A minimum of 25-30 individual samples in a population has been reported as sufficient to estimate allele frequencies and population genetic diversity (Hale et al. 2012). PCRs were performed using approximately 1.5 μL of genomic DNA (30–50 ng) as the template. Reactions were conducted under dark conditions to minimise exposure of the fluorescent labelled primers to light.

PCR amplified products were outsourced for fragment analysis via capillary electrophoresis to Barcode Biosciences Private Limited, Bengaluru. The results obtained as peaks corresponding to fragment size were visualised in Geneious R10 (and recent versions) (https://www.geneious.com). After calibration of the ladders (viewed under the LIZ fluorescent channel) as size standards, microsatellite peaks were called in the 6FAM fluorescent channel. Alleles were defined as fluorescent peaks, that exhibited a characteristic microsatellite stutter, ensuring a minimum separation of 4 bp between successive allele peaks. We estimated the number of alleles for each microsatellite marker locus for all 25 individuals and calculated the expected heterozygosity from the dataset as 1-Σ(p)², where p is the frequency of each allele at a given locus (Table 3). This allowed us to subset the appropriate microsatellite marker loci based on their information content and efficacy in various genetic analyses (Table 3 and Table 4).

**Table 3:**
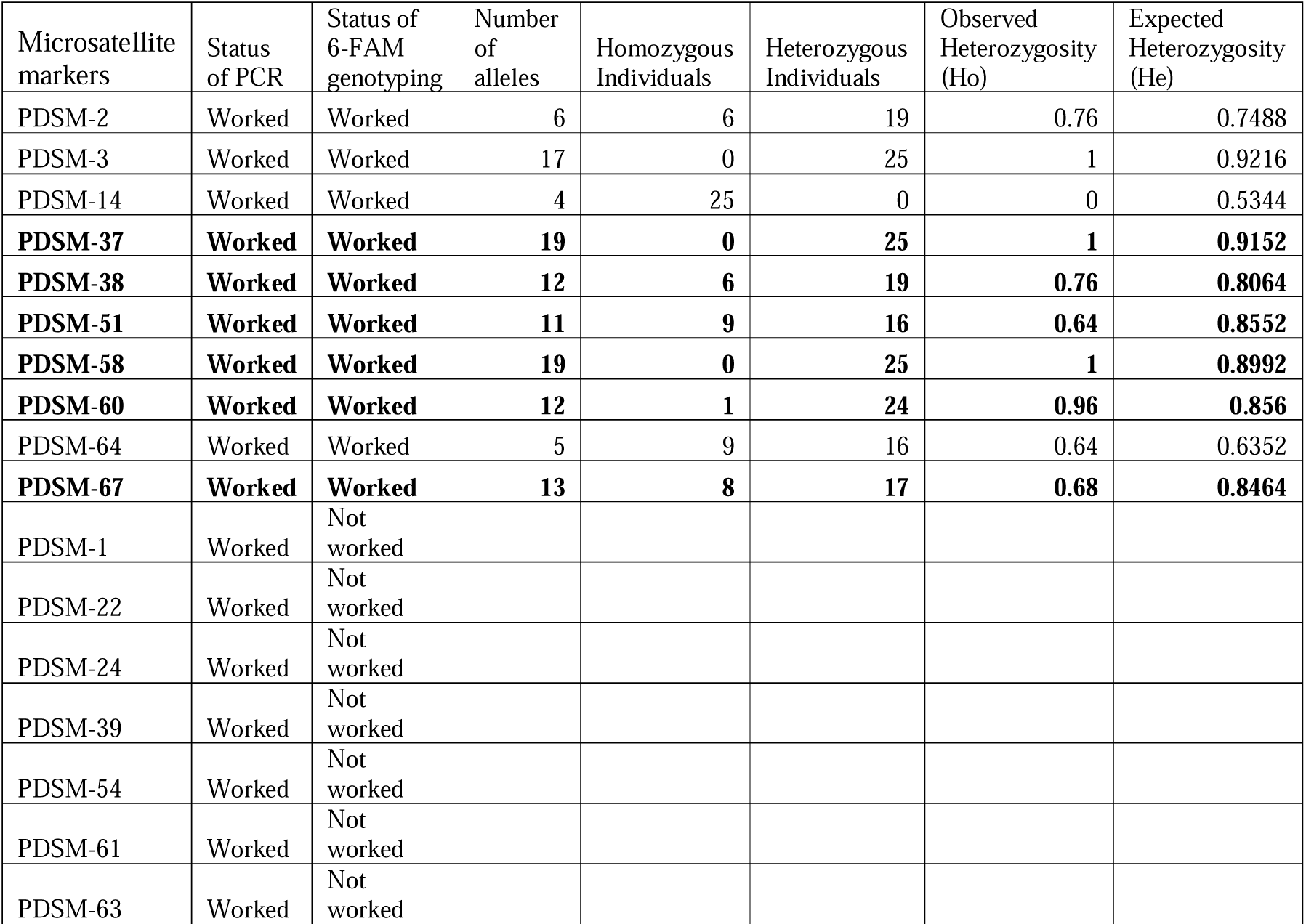
Microsatellite markers and results of genotyping 25 *P. dorsalis* individuals. Markers with high heterozygosity (expected and observed) and amplified consistently are marked in bold and were considered for final analysis.

**Table 4:**
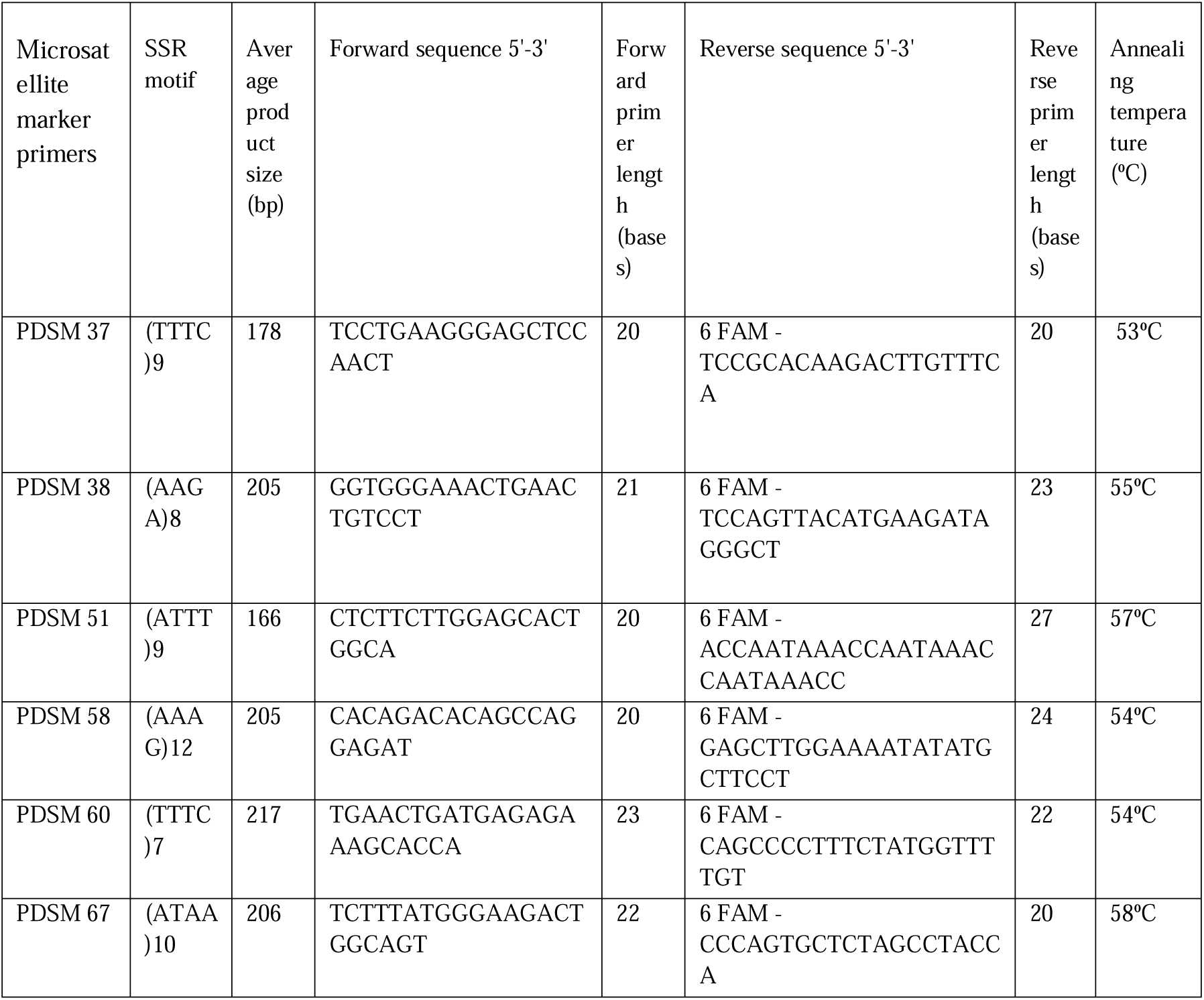
Final list of six microsatellite markers used for the population-level genetic analysis. The annealing temperatures and primer information of the fluorescently labelled primers are provided.

### 2.9 Analysis of allele genotype diversity

A total of 325 tagged *P. dorsalis* individuals sampled from the four years – 2015, 2016, 2021, and 2022, were successfully genotyped and included in the final analysis. Triplicates (or more) of PCR amplifications were performed for each individual DNA sample for each microsatellite marker loci. However, on rare occasions, we were unable to obtain consistent allele information for a few DNA samples and for certain microsatellite marker loci. Therefore, individuals that were genotyped for at least 5 out of 6 microsatellite loci were pooled together to estimate allele frequencies (Table 5). Hardy-Weinberg equilibrium was tested for each microsatellite loci to detect deviations and investigate the presence of null alleles using CERVUS 3.0 (Kalinowski et al. 2007).

**Table 5:**
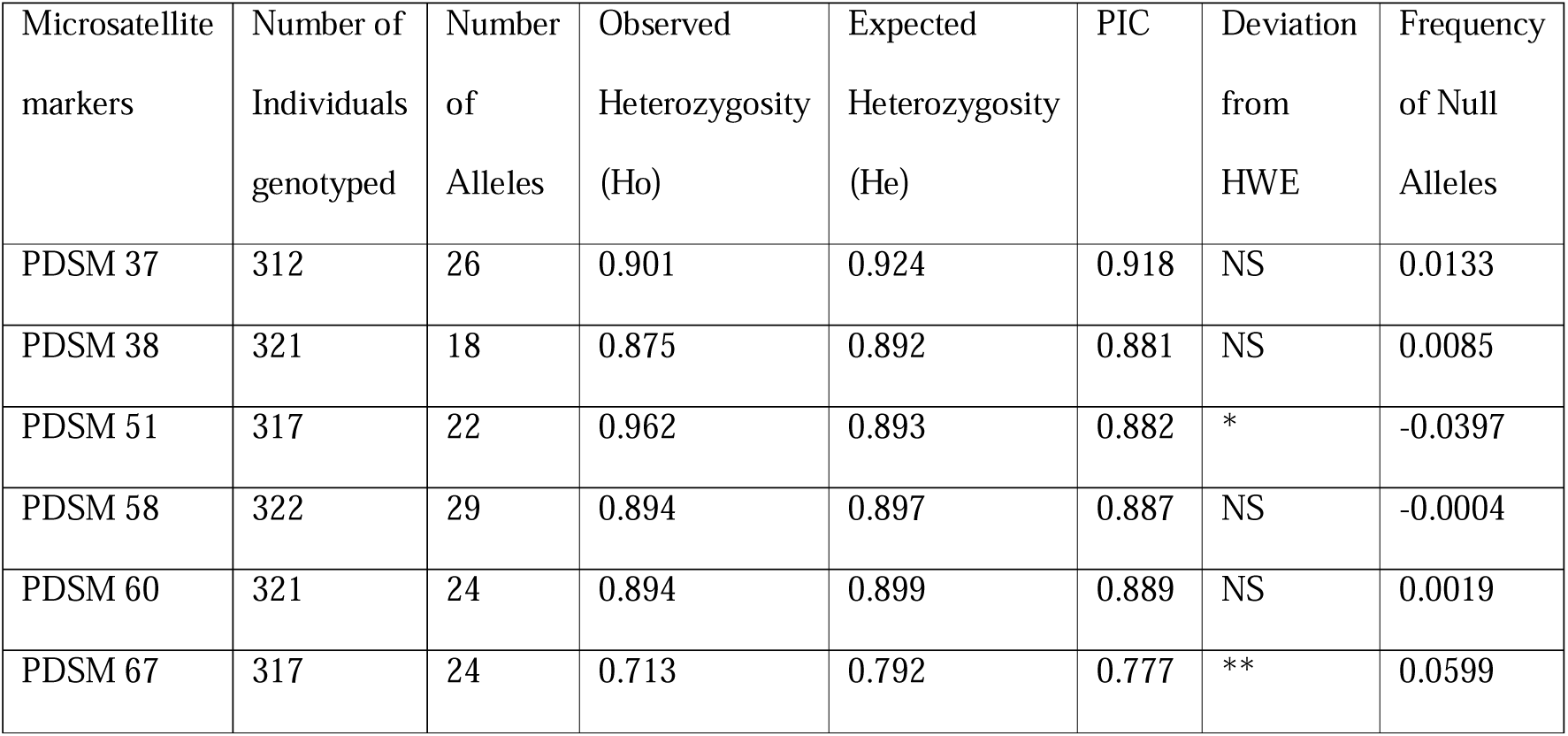
Analysis of genotypic diversity and presence of null alleles of individuals genotyped in 2015, 2016, 2021, and 2022 (N =325 unique individuals).

| Microsatellite markers | Number of Individuals genotyped | Number of Alleles | Observed Heterozygosity (Ho) | Expected Heterozygosity (He) | PIC | Deviation from HWE | Frequency of Null Alleles |
|---|---|---|---|---|---|---|---|
| PDSM 37 | 312 | 26 | 0.901 | 0.924 | 0.918 | NS | 0.0133 |
| PDSM 38 | 321 | 18 | 0.875 | 0.892 | 0.881 | NS | 0.0085 |
| PDSM 51 | 317 | 22 | 0.962 | 0.893 | 0.882 | * | -0.0397 |
| PDSM 58 | 322 | 29 | 0.894 | 0.897 | 0.887 | NS | -0.0004 |
| PDSM 60 | 321 | 24 | 0.894 | 0.899 | 0.889 | NS | 0.0019 |
| PDSM 67 | 317 | 24 | 0.713 | 0.792 | 0.777 | ** | 0.0599 |

## 3 Results

### Evaluation of the microsatellite markers using 25 individuals for the *P. dorsalis* population at Rishi Valley

For our preliminary analyses of allele genetic diversity in the population, we performed PCRs using 17 fluorescently labelled primer pairs on 25 *Psammophilus dorsalis* individuals. Of the 17 primer pairs tested, we find that 10 primer pairs showed proper amplification (Table 3). Eight out of these ten markers showed high expected heterozygosity (He > 0.7) (Table 3). Among these eight markers, although markers PDSM 2 and PDSM 3 showed high heterozygosity, they failed to amplify consistently in our subsequent PCRs. Therefore, six microsatellite markers (PDSM 37, PDSM 38, PDSM 51, PDSM 58, PDSM 60, and PDSM 67) that amplified consistently were selected for the population-level genetic analysis (Table 4).

### 3.2 A roadmap to the *Psammophilus dorsalis* population in Rishi Valley: analysis of genotypic diversity and presence of null alleles

All selected six primer pairs identified from the initial analysis were used in the population-level genetic analysis. We sampled and genotyped 325 *Psammophilus dorsalis* individuals across four years/generations using the primer pairs for the six microsatellite loci (Table 4). We find that for the six microsatellite loci that were genotyped, allele numbers varied from 18-29 and observed heterozygosity varied between 0.71-0.96, indicating good diversity in alleles in the genotyped population (Table 5). Locus PDSM 67 showed the lowest observed heterozygosity (Table 5), largely because most individuals genotyped had a common allele at 150bp. This could indicate the presence of null alleles at PDSM 67 marker locus (Table 5).

The estimated frequency of null alleles, however, was only 0.06 for PDSM 67. Many studies have reported that the presence of microsatellite null alleles with frequencies less than 0.2 may only have minimal effect on the exclusion of false parents (Bruford and Wayne 1993; Dakin and Avise 2004). Thus, we indicate that the six microsatellite marker loci can be sufficient for detailed genetic analysis such as relatedness, heritability, genotype-by-environment interactions, fitness, and trait evolution in *Psammophilus dorsalis* (Table 5).

## 4 Discussion

This study focuses on characterisation and optimisation of microsatellite markers for genetic analyses of an emerging lizard study system, *Psammophilus dorsalis*. Males and females are both charismatic in their appearance and behaviour (Figure 1); this has led to this species being the centre of studies focussing on the ecology and evolution of phenotypes (behavioural, colour and morphological), life-history evolution, and physiological response to thermal and anthropogenic stress (Amdekar and Thaker 2019; Batabyal and Thaker 2017; Balakrishna et al. 2016; Valiya Parambil and Isvaran 2025; Deodhar and Isvaran 2017; Ranade and Isvaran 2022; Radder, Saidapur, Shine, et al. 2006; Radder, Saidapur, and Shanbhag 2006). Due to its widespread abundance in urban and rural habitats in southern India, the species is subject to various anthropogenic stressors and is important as a model system to study effects of anthropogenic factors and climate change on animal populations (Balakrishna et al. 2016; Mohanty et al. 2021; Valiya Parambil and Isvaran 2025). Owing to its short lifespan of one year in the wild, this species provides an excellent opportunity to use genetic analyses to address questions related to trait evolution, population genetics, species phylogeny and demographic history. Such studies can be conducted to yield observable patterns within short periods and especially, within the tenure of a doctoral dissertation.

Our study is the one of the first few studies to perform genetic analyses of a population of lizards in India. Using six microsatellite marker loci for *Psammophlius dorsalis*, we report high allele diversity, 18-29 alleles per locus, and high heterozygosity ranging from 0.71-0.96. Only two markers out of the six showed slight deviation from Hardy Weinberg Equilibrium (HWE) with null allele frequencies below 6%. Studies describing microsatellites in other lizard species and agamids in particular, have used at least six microsatellite marker loci; however, these studies reported low allele diversity per locus (Lebas and Spencer 2000; Schwartz et al. 2007; Hua et al. 2012). Microsatellites characterised for the ornate dragon lizard (*Ctenophorus ornatus*), the first microsatellite study on agamid lizards, used six marker loci, for which the number of alleles was 5-12, and two loci showed deviation from HWE as null alleles (3% and 8.9% respectively) (Lebas and Spencer 2000). Characterisation of microsatellites in the Reevese’s butterfly lizard (*Leiolepis reevesii*), in China, used 25 microsatellite loci and showed allele diversity of 2-18 alleles per locus and observed heterozygosity ranging from 0.0 – 0.93 (Hua et al. 2012). In Australian agamids, 15 microsatellite loci were used across species in the genera *Amphibolurus, Ctenophorus, and Physignathus*(Schwartz et al. 2007). The study revealed that these microsatellites showed amplification across genera and were highly polymorphic (number of alleles 1-25 per loci), allowing these microsatellites to be used across agamids of Australia (Schwartz et al. 2007). We observed high allele diversity and heterozygosity in *P. dorsalis* with six microsatellite marker loci, and we suggest that these microsatellites could also serve as a starting point for characterising microsatellites in other Indian agamids.

The high microsatellite allelic variation between *P.dorsalis* individuals observed in our study is optimal to identify and estimate between individual relationships within small populations. Microsatellite markers are still the best option given that 150-200 individuals per year need to be genotyped for such individual level studies and microsatellite markers are cost effective while providing sufficient information. In comparison, while Single Nucleotide Polymorphisms (SNPs) from whole genome analyses provide in-depth information, they yield low variation between individuals and incur a high cost of next-generation sequencing for a large set of individuals(Flanagan and Jones 2019).

In conclusion, we identify microsatellites as a potential marker for individual level analyses of genetic relationships in *Psammophilus dorsalis*. These markers can be used to identify parent-offspring relationships, which allows for the estimation of the reproductive success of males and females. Such information can be used to estimate the fitness of individuals displaying different traits, selection gradients and thus, the dynamics of trait evolution. The markers we developed can also be used to estimate the relatedness of individuals, which can be used to address questions regarding heritability and genotype-by-environment effects in traits. This study, thus, provides genetic resources for future research on the evolutionary ecology of this model system and as a resource for similar studies on other Indian agamid lizards.

## Acknowledgements

We thank Indian Institute of Science for providing institutional facilities. We thank Rishi Valley school and Nature Conservation Foundation for logistic support at our field site. We thank Somnath P, our field assistant who has been integral to the collection of the lizard tissue samples and training researchers in field work. We thank all previous doctoral students; Shreekant Deodhar, Devica Ranade, Aravind Sridharan, who have coordinated the long-term field data collection. We thank all the PhD students, researchers, and interns who caught wild lizards and collected tissue samples for molecular analysis, especially Swapna Lawrence. We thank all the interns and PhD students who contributed to the molecular lab work, helped carry out the optimisation of methods, and generating genotyping data: (interns) Manali Banerjee, Akanksha Singh, Devarun Bharadwaj, Joanrose John, Gayathri Pramod, (PhDs) Dheeraj C L, and Abigail Haokip. We thank Ananya Jana for training in Geneious Prime. We thank Evolving Phylo lab at Centre for Ecological Sciences for providing workspace for molecular lab work. We thank Advait Pai for the *Psammophilus dorsalis* lizard photograph.

## Animal Ethics Statement

The capturing, tagging, and handling of animals used in the study was approved and cleared by the Indian Institute of Science (IISc) Institutional Animal Ethics Committee (CAF/Ethics/605/2018, CAF/Ethics/834/2021).

